# Spatially defined immune niches identify a subset of Treg producing FGF2 to support matrix-associated immune suppression in metastatic HNSCC

**DOI:** 10.64898/2026.12.29.777249

**Authors:** Tsai-Ying Chen, Ting-Chun Chou, Li You, Maria Teresa Lopez Cascales, Muzammil Khan, Shaozhuo Huang, Younes Azdad, Patrick Boskovic, Jose Angelito U Hardillo, Swati Garg, Reno Debets, Miao-Ping Chien

**Author notes:** These authors contributed equally (Swati Garg, Reno Debets, Miao-Ping Chien).

## Abstract

Although CD4+ T-cell infiltration is generally associated with antitumor immunity, how the spatial organization and functional states of these cells contribute to metastatic progression remains poorly understood. Here, we apply spatially resolved functional single-cell sequencing (spatial FUNseq), which enables imaging-guided selection and transcriptomic profiling of individual cells from living tissues, to characterize CD4+ T-cell-defined immune niches in metastatic and non-metastatic human papillomavirus-negative head and neck squamous cell carcinoma (HNSCC). We find that, despite reduced overall CD4+ T-cell infiltration, metastatic tumors harbor CD4+ T-cell-rich niches selectively enriched in regulatory T-cell and matrix-associated fibroblast programs. Cell-cell interaction analysis identifies fibroblast growth factor 2 (FGF2) as a potential mediator of crosstalk between regulatory T cells and malignant cells. Functional experiments show that FGF2 induces collagen production in HNSCC cells and that tumor-derived soluble factors induce FGF2 expression in T cells. In turn, conditioned medium from FGF2-treated tumor cells promotes regulatory T-cell-associated transcriptional programs. These findings suggest a reciprocal tumor-T cell circuit that reinforces a matrix-associated immunosuppressive microenvironment and reveal a potential matrix-remodeling function of regulatory T cells in metastatic HNSCC.

**Highlights:**

- CD4+ T cells cluster with cancer associated fibroblast in HPV negative metastatic HNSCC.
- CD4+T cells produce fibroblast growth factor-2 to promote cancer associated fibroblast.
- HNSCC tumor cells treated with recombinant FGF2 in vitro, can induce FGF2 transcription in T cells.

## Introduction

Incidence of head and neck squamous cell carcinoma (HNSCC) is the sixth most among all cancer types worldwide^1^, where chronic exposure to alcohol, tobacco or human papillomavirus (HPV) infection are the known risk factors^2^. At the time of diagnosis, about 60% of patients present with locoregionally advanced disease including lymph nodes, and about 10% with distal metastasis, mostly in lungs. Post treatment recurrence and development of metastatic disease is often seen in about 15-50% patients^3^, which reduces the 5-year survival rate from about 50% in HPV negative,-or-90% in HPV positive cases to below 20%^4^. While immunotherapy has entered the first line treatment, only one in five patients respond to it^5^, highlighting a need to improve our understanding of tumor-immune microenvironment, especially in HPV negative-metastatic HNSCC.

Single cell transcriptomic approaches have identified cellular heterogeneity in HNSCC tumor microenvironment associated with age, sex, oncogenic drivers, HPV status and malignant cell state^6–9^. Advances in spatial transcriptomics have provided context specific, high resolution, gene expression information of tumor-immune microenvironments (TIME)^10^.

Recently, two distinct spatial programs of epithelial-to-mesenchymal transition (EMT) were identified in HPV negative HNSCC: a fibroblast associated partial EMT program at leading edge (LE) Or invasive front, and myeloid associated program at tumor core(TC)^11^. An association between LE gene signature with worse clinical outcome has previously been established^12^. Role of cancer associated fibroblast rich stroma in modulation of tumor infiltrating CD8T cells, and poor disease outcome, is known through data from spatial transcriptomics and multiparametric imaging^13,14^. However, a clear analysis of spatial programs associated with metastasis, the worst prognostic indicator is still missing.

In HNSCC tumor microenvironment, Immune cell composition is the strongest influencer of treatment response, where infiltration and cellular state of cytotoxic T-lymphocytes are often linked to the disease outcome^15,16^. In addition to the infiltration level, and cell state, immune cell clustering of B and CD4+T cells at the invasive edge of tumor in early stage HNSCC has been associated with good outcome^17^. Given that CD4+T cells are important for immunotherapy response and tumor cytotoxicity in HNSCC^18,19^, a clear contextual study of CD4+T cells in HPV negative-metastatic HNSCC can help deepen our understanding of HNSCC tumor-immune microenvironment.

Here, to understand the molecular programs underlying metastatic versus non-metastatic HNSCC, particularly in the spatial context of CD4+ T cells, we leveraged our spatially resolved functional single-cell sequencing platform^20^ (spatial FUNseq), which integrates live-tissue imaging with spatially targeted single-cell transcriptomic profiling. Unlike conventional spatial transcriptomic approaches that mainly rely on fixed or frozen tissue sections, spatial FUNseq enables the identification and selective isolation of individual cells from imaging-defined microenvironments in living tissues, allowing for deeper transcriptomic profiling with greater gene detection sensitivity through whole-cell RNA capture. Leveraging this unique capability, we defined immune niches based on local CD4+ T-cell densities and selectively isolated cells from CD4+ T-cell-dense (‘niche’) and CD4+ T-cell-sparse (‘non-niche’) regions across three pairs of metastatic and non-metastatic HPV-negative HNSCC samples for single-cell RNA sequencing. We identified a selective enrichment of matrix-cancer associated-fibroblasts (m-CAF) population in CD4 high density niches. The CD4+T cells within the defined niches in metastatic HNSCC showed a regulatory T cell signature. HNSCC tumor cells in CD4 low density non-niches in metastatic samples showed high degree of overlap with secretory malignant programs and abundance of SPP1+ macrophage signature. Multiparametric immunofluorescence data from 33 samples (n=16 meta, 17 non-meta) identified a significantly lower CD4+T infiltration in metastatic HNSCC compared to non-meta. Cell-cell interaction analysis suggested previously undefined FGF2-FGRF1/ANXA2/S100A6-COL axis where CD4+T cells in metastatic HNSCC secrete fibroblast growth factor-2 that drives collagen production – a fibroblast associated feature. In-vitro experiments validated collagen production from HNSCC cell lines after treatment with recombinant FGF2. Moreover, transcriptomics of T cells incubated with spent medium of HNSCC cell lines showed increased mRNA expression of FGF2. T cells incubated with spent media of HNSCC cells previously treated with rh-FGF2 showed a selective upregulation of Treg associated genes.

## Results

### Spatial FUNseq reveals differences in CD4 neighborhoods in metastatic and non-metastatic HNSCC

Anti PD-1 therapy is the first line treatment of refractory, metastatic HNSCC^21^, where tumor specific MHC-II mediated CD4+T cells activation, cytotoxicity and induced PD1 expression determine the therapy response^18^. CD4+T cell infiltration, and spatial distribution, specifically the clustering of CD20+B and CD4+T cells at the leading edge determines disease outcome in early stage HNSCC^17,16^ (Fig. S1A). Therefore, we set out to investigate areas with differing CD4 clustering to understand the underlying mechanisms in metastatic and non-metastatic HNSCC. To profile the TIME, we collected freshly resected HNSCC tumors from three metastatic and three non-metastatic HNSCC patients. Live tissues were stained with anti CD4 antibody, and counter stained with DNA dye in presence of a photoactivable reagent. Samples were processed and imaged with assistance of real-time image analysis to define CD4 dense ‘niche’ and sparse ‘non-niche’ areas, following the previously described CD20 cluster score strategy^17^. Using our custom-built, ultrawide filed of view, photoactivation platform integrated with FUNseq pipeline^20^, we selectively photo-labeled CD4 positive and CD4 negative cells from defined ‘niche’ and ‘non-niche’ areas. Cells were collected based on CD4 and photoactivation signal using fluorescent activated cell sorter (FACS) for transcriptomics from dissociated tissue post photo-labeling (Fig. 1A, S1B, methods).

**Fig. 1:**
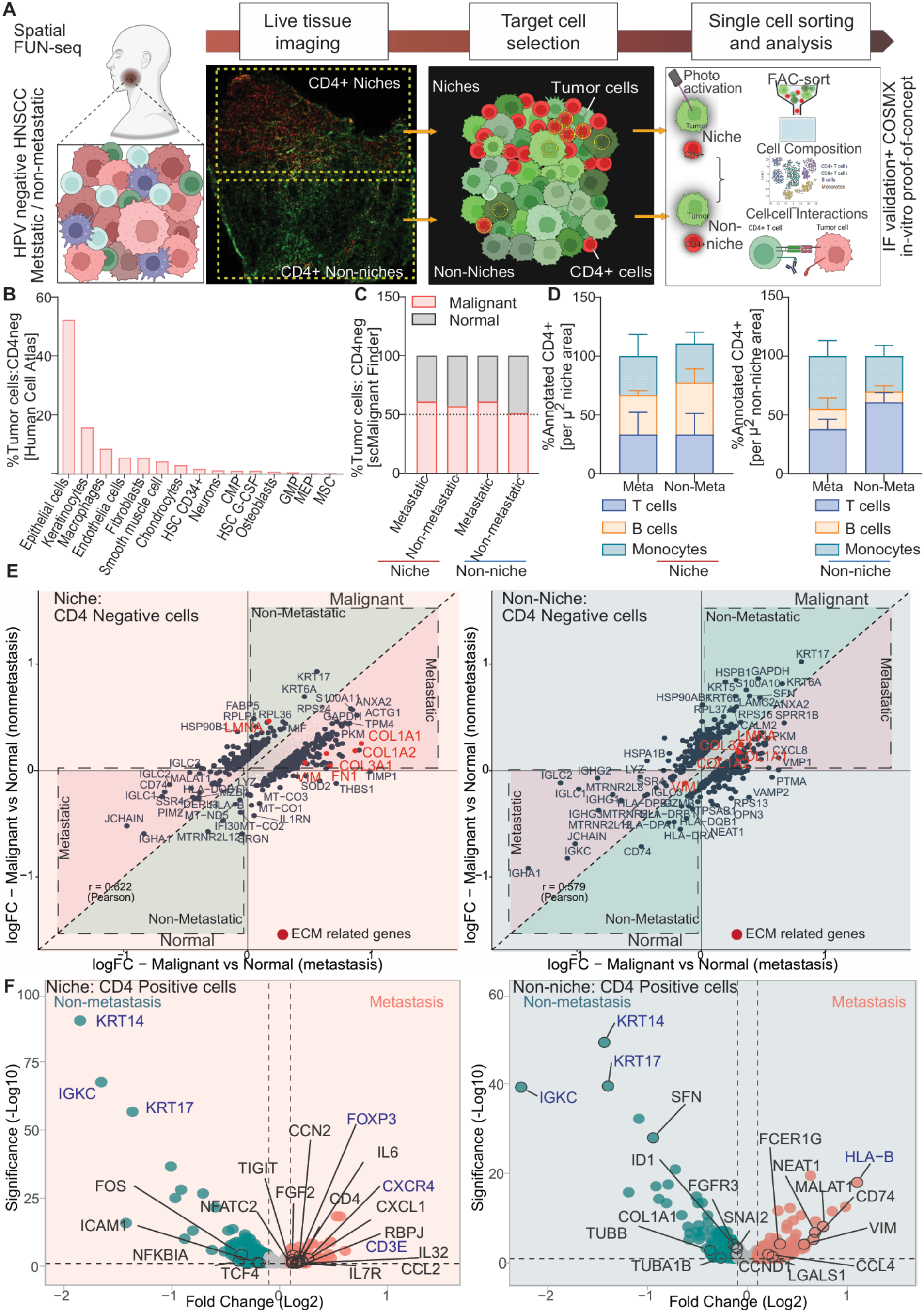
Cell compositions in defined niches of tumor microenvironment differ based between metastatic and non-metastatic HNSCC. **A.**Using Spatial functional sequencing (FUNseq) pipeline, five metastatic and five non-metastatic, HPV negative, treatment naïve, HNSCC tumor tissues were stained using CD4 antibody in combination with DNA and photoactivable dyes; niche areas were defined as the regions with enriched CD4 density. CD4 positive and CD4 negative cells from defined CD4 niche and non-niche areas were selectively photo labeled, prior to tissue dissociation and FACS sort for single cell RNA sequencing. **B**. Cells isolated based on the photoactivable dye, and an absence of surface CD4 expression were typed using human cell atlas which identified majority of the cells (∼65%) to be of epithelial and keratinocyte lineage, called ‘Tumor cells’ in further analyses. Fibroblast, macrophages, endothelial and muscle cells were also identified within this population. **C.** Single cell malignant finder tool identified more than half of the CD4 negative cells to be malignant, in metastatic samples. In regions defined by a low CD4 density, malignancy status dropped slightly for non-metastatic samples. **D.** CD4 positive cells in high density (left) niche and low density (non-niche) regions were typed in three major cell types based on scRNAseq signature—T cells, B cells and monocytes. Bar graphs show distribution of these cells per square micron area of the defined regions suggesting a differential enrichment of cell types, especially in non-niche regions (right) where in metastatic samples monocytes are enriched compared to T cells in non-metastatic samples (right). **E.** Gene expression differences were calculated between malignant and normal cells defined by scMalignantFinder on CD4 negative tumor cells isolated from defined regions in metastatic and non-metastatic samples. While the malignant programs remained largely similar between metastatic and non-metastatic settings, ECM related genes showed a specific enrichment in metastatic samples, diverging away from the diagonal (upper-right quadrant) in niches defined by CD4 density (left). In non-niche areas (right) defined by low CD4 density, malignant programs did not diverge between metastatic and non-metastatic samples, but a marked difference in ‘normal’ cell composition was observed (lower-left quadrant), with an enrichment of MHC-II genes in non-metastatic cells. **F**. Volcano plot showing differential gene expression analysis of CD4 positive cells isolated from high CD4 density—niche regions (left) and non-niche (right) regions suggesting T cell activation associated genes uin niche and myeloid associated genes to be enriched in metastasis compared to non-metastasis in non-niche.

Following the quality control, 971 CD4 negative, 966 CD4 positive cells from metastatic samples; and 1026 CD4 negative, 1106 CD4 positive cells from non-meta samples were retained for downstream analysis (Table S1). To avoid hyper representation of a patient specific feature, inferred CNV analysis was performed which confirmed near equal contribution from all samples. We first subjected all CD4 negative cells to cell typing using single cell RNA human cell atlas and found cells of epithelial and keratinocyte lineages to be the major contributors. This suggested that within collected CD4 negative cells more than 65% were actually from active squamous cell carcinoma lesions(Fig 1B). Because in spatial context, some of the CD4 negative cells ought to be the normal cells, we first applied single cell malignant finder^22^ to identify relative frequency of malignant and normal cells in all collected conditions. Unsurprisingly, malignant cell frequency was higher in metastatic HNSCC in both defined niche and non-niche areas (Fig. 1C). Since CD4 is known to express on monocytes in addition to the T cells, and the antibody can passively bind Fc receptors on B and plasma cells in live tissues, we tried to estimate a relative frequency of monocytes, B and T cells in collected CD4 positive cells per square micron area of niche and non-niche regions. Here, we observed that while in niche areas, CD4 positive cells from meta and non-meta samples had a uniform distribution, more monocytes instead of T cells were captured in non-niche areas of metastatic samples (Fig. 1D).

To identify the malignant state specific genes we compared malignant and normal cells defined by scMalignant finder in metastatic and non-metastatic HNSCC tumors. While the difference between malignant and normal state remained largely the same in meta versus non-meta HNSCC, some degree of divergence was observed in the context of CD4 clustering defined as niche and non-niche. The cells from niche areas showed a divergence of malignant programs in metastasis with specific enrichment of extracellular matrix (ECM) genes such as *COL1A1*, *COL1A2*, *ACTG1*, and *FN1*; and epithelial-to-mesenchymal transition (EMT) associated genes such as *VIM* (Fig.1E left). In non-niche conditions, divergence of malignant programs was not very noticeable, rather the normal cells in meta samples showed an enrichment of immunoglobulin family genes, and in non-meta samples specific enrichment of MHC-II family genes such as *HLA-DRA*,*HLA-DQB1*, *HLA-DRB* was seen (Fig. 1E, right).

Differential gene expression analysis of cells that stained positive for CD4 in niche areas between meta and non-meta samples revealed an upregulation of T cells activation-regulation associated genes such as *CD3E*, *IL7R*, *CXCR4*, and *FOXP3* in metastatic HNSCC, compared to non-meta HNSCC which showed a differential expression of activation associated transcription factors such as *NFATC2*, *NFKBI1*, *TCF4*, and *FOS* (Fig.1F, left). Cells that stained positive for CD4 in non-niche areas showed a differential enrichment of monocyte-like gene signature in metastatic HNSCC with upregulation of *LGALS1*, *CCL4*, *NEAT1* and *MALAT1*. Cytoskeleton associated genes such as *TUBB*, *TUBA1B*, and *SFN* were differentially enriched in CD4 positive cells from non-metastatic HNSCC. Some degree of epithelial contamination was observed, especially in non-metastatic samples.

To further understand the cellular neighborhoods captured by the spatial FUNseq, we utilized the recently published single cell atlas of HPV negative head and neck cancer that integrated six publicly available datasets encompassing 23,2015 cells^6^. Uniform Manifold Approximation and Projection (UMAP) overlay of cells collected from CD4 dense and sparse niche and non-niche regions of metastatic and non-metastatic samples showed a clear abundance of malignant fibroblast like cells (yellow) in CD4 dense niche areas of metastasis HNSCC whereas the majority of malignant cells in non-meta samples were retained in epithelium cluster (Fig. S1C,D). On a closer look some of the cells identified as malignant by scMalignant finder expressed the canonical T cell genes such as *CD3E*, *CD3D* and *TRAC* (Fig. S1E). About a third of malignant cells in metastatic niche regions were identified as immune contamination, of which more than 60% were CD4 and CD8 double negative transitional state T cells which scMalignant finder is incapable of discriminating as true normal or malignant^22^ (Fig. S1F). These analysis suggest a careful consideration of spatial transcriptomics data, as the most popular tools can identify cells on their transcriptomic signature but the transitional states might be misidentified.

These data show that while spatially defined niches are capable of capturing a spectrum of various populations, subtle differences in cell compositions and associated functions might only be noticeable in the context magnification. In HNSCC, metastatic malignant programs diverged from normal only in CD4 dense clusters which could not be otherwise picked up at a global level. Considering the population contaminations, for downstream analysis of tumor cells, we removed cells expressing *CD3E*, *CD3D*, and *TRAC* genes. Analysis of CD4+ T cell associated gene networks was done after filtering out cells expressing keratins.

### CD4 dense niches in metastatic HNSCC support biosynthetic programs, matrix-associated CAFs and regulatory T cells

Having captured the tumor cells from metastatic and non-metastatic HNSCC, we first asked what is the difference in gene programs associated with their malignant cells. To this, we overlaid the differential gene expression between meta versus non-meta tumor cells. Genes associated with non-metastatic tumor cells showed a high degree of overlap between the cells collected in niche and non-niche regions. In metastatic HNSCC gene programs diverged substantially in the spatial context of CD4 clustering. Association of *LAMC2,* often reported in HNSCC prognosis^23,24^ was noted in non-metastasis whereas the robust metastasis associated genes regardless of the tumor cell capture site, enriched for MHC-I antigen presentation(Fig. 2A). Over expression of MHC-I pathway genes is reported to dampen effector T cell activity in HNSCC ^14^. This suggests that tumor-immune interactions and not just the tumor cell intrinsic programs are the key defining factor of the metastatic disease.

**Fig. 2:**
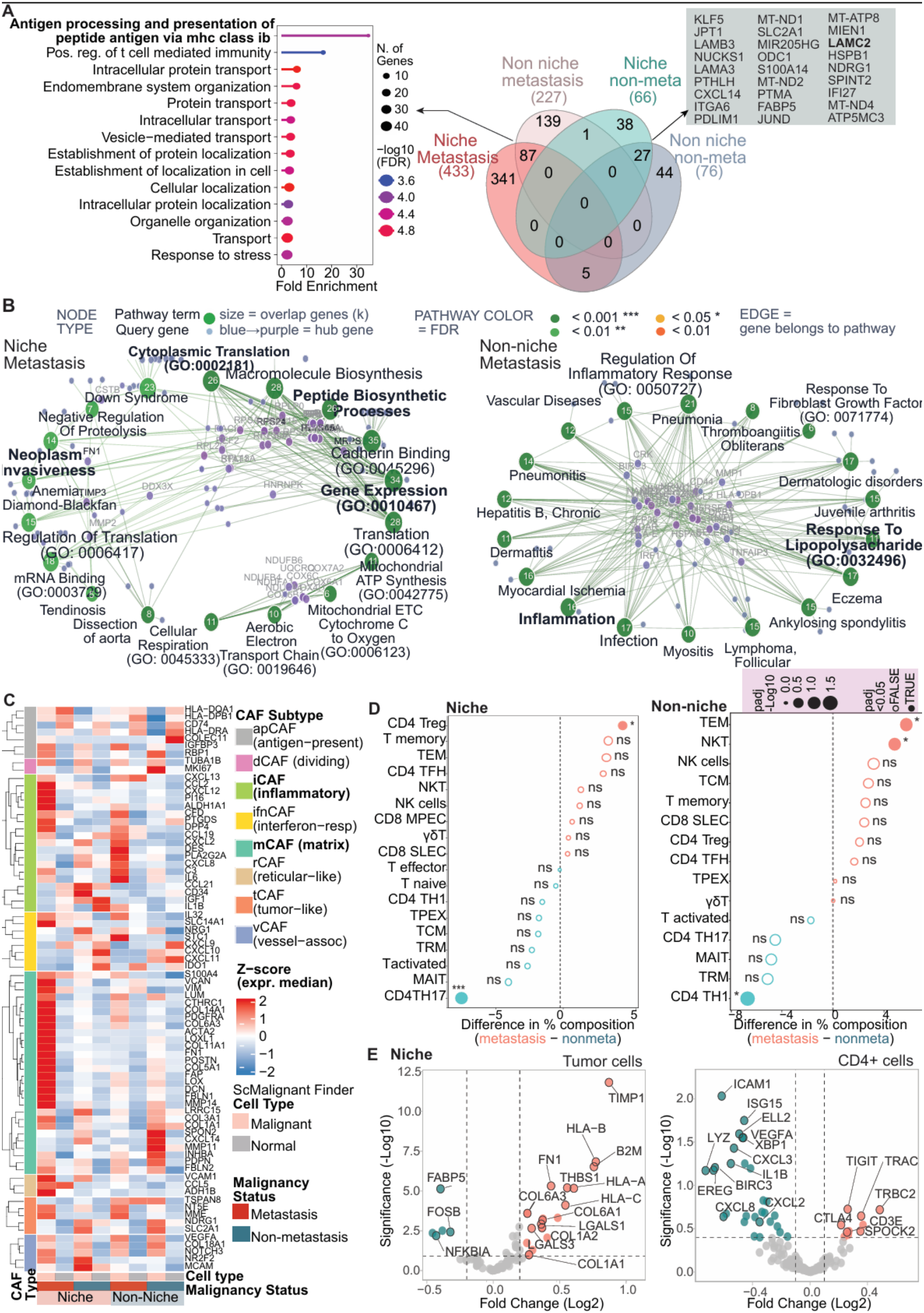
Selective enrichment of cancer associated fibroblast and regulatory T cells in immune niches defined by high CD4 density in metastatic HNSCC. **A.** Venn diagram showing overlay of differentially expressed genes in CD4 negative tumor cells between conditions. Metastatic programs common in cells from niche and non-niche regions show an enrichment of MHC-I antigen presentation pathways, vesicle mediated transport and intracellular localization whereas non-metastatic tumor cells show enrichment of LAMC2, CXCL14, ITGA6 with a relatively high degree of overlap between niche and non-niche. **B.** Gene network analysis of differentially expressed genes in metastatic tumor cells from niche areas show terms associated with gene expression, cytoplasmic translation, and neoplasm invasiveness (left); metastatic tumor cells from non-niche areas showed gene programs associated with chronic inflammation and infection such as response to lipopolysaccharide. **C.** Heatmap showing expression of genes defining different cancer associated fibroblast types described by Cords et al. A relative enrichment of matrix associated CAFs in metastatic malignant cells from niche region, and inflammatory CAFs in metastatic malignant cells from non-niche regions is observed whereas antigen presenting CAFs were largely associated with normal cells. **D.** Dot plot showing relative distribution of T cell subtype defined by Masopust et al based on gene expression profile on CD4 positive cells from niche (left) and non-niche(right) regions, in metastatic (salmon) and non-metastatic (teal) samples, suggesting differential enrichment of regulatory T cells and TH17 in meta and non-meta niche cells respectively. **E.** Differential analysis of gene associated with immuno-modulatory functions in cells from niche region shows MHC-I, galectins and collagens to be associated with metastatic tumor cells compared to non-metastatic (left). Enrichment of T cell exhaustion associated genes is observed in metastatic T cells (right).

In the CD4 dense niches, metastatic HNSCC cells differed from non-metastatic disease in gene programs associated with protein translations, ATP production, cadherin binding and neoplasm invasiveness. Metastatic cells from non-niche areas differentially expressed programs associated with inflammatory responses and response to bacterial lipopolysaccharide (LPS) (Fig. 2B). An increased production of translation associated proteins in metastatic HNSCC^25^, and of bacterial LPS induced PD-L1 expression and epithelial to mesenchymal transition in locoregional metastasis has been previously noted^26^. To further understand the spatial programs associated with metastatic and non-metastatic HNSCC in functionally defined niches, we overlaid the differentially enriched genes in meta versus non-meta in niche and non-niche regions with recently published spatial metaprograms in HNSCC^11^. Here, we found that tumor cells from CD4 dense niche areas in metastatic samples enriched for Fibroblast metaprograms (MP), and from non-niche areas enriched for secretory malignant and senescent MP. Non-metastatic HNSCC showed an overlap with pEMT MP regardless of their spatial localization and on gene ontology showed terms like focal adhesion, malignant neoplasm of the mouth (Fig S2A-B).

Differential enrichment of fibroblast metaprograms in the niche tumor cells of metastatic HNSCC, inspired us to investigate the fibroblast cell type further. We analyzed single cell RNA expression across the eight cancer associated fibroblast (CAF) types based on the single cell RNA and spatial proteomics signature^27^. This analysis revealed that metastatic tumor cells from niche areas showed significant abundance of matrix CAFs, specially the POSTN+ cluster associated with matrix remodeling, barrier formation and irresponsiveness to immunotherapy^28^, along with the reticular-like CAFs associated with naïve T cell homing ^29^, suggesting a ‘bait and trap’ kind of scenario in metastatic niche areas. Tumor cells from non-niche areas in metastatic HNSCC showed enrichment of inflammatory CAFs associated with cytokine secretion ^30^. Non-metastatic HNSCC cells from niche areas did not show a clear CAF association but some amount of MMP11 + POSTN- mCAFs associated with EMT programs was seen cells from non-niche areas (Fig. 2C). This analysis aligns with the initial findings of the spatial metaprograms where in metastasis tumor cells from niche areas show fibroblast MP, and from non-niche the malignant-secretory MP but the non-metastatic HNSCC only show partial EMT metaprograms.

Because the antigen presenting interactions with T cells seemed to be the key defining feature of metastasis, we investigated the T cell sub-types associated with metastatic and non-metastatic setting in CD4 dense and sparse areas based on the T cell nomenclature guideline v1.0^31^. A differential cell composition analysis revealed selective enrichment of CD4 regulatory T cells (CD4Trg) in metastatic niche areas whereas in non-metastatic HNSCC, the CD4 dense niches had significantly more CD4TH17 (Fig. 2D, left). In non-niche areas of metastatic HNSCC T effector memory (TEM) and NKT cells were more abundant compared to non-meta where CD4TH1 was the most differentially enriched T cell population (Fig. 2D, right). Together these data suggest that while immune cell clustering has a good prognostic implication in HNSCC^17^, the CD4 high density clusters in metastasis and non-metastasis contain functionally different cells, where in non-metastatic settings the anti-tumor immunity asserting TH17 cells^32^ are enriched; immunosuppressive Tregs^33^ are the major CD4+T cell population in metastasis.

To further explore this notion of ‘immune-suppression’ in metastatic HNSCC, we focused on reported immunomodulatory markers on tumor and T cells and found that galectins and MHC-I genes on metastatic tumor cells, along with exhaustion associated *TIGIT*, *CTLA4*, and *SPOCK2* to be upregulated on CD4+T cells in CD4 dense niches of metastasis compared to non-meta HNSCC (Fig. 2E). Similar analysis on non-niche areas showed chemokine ligands and MHC-II genes on tumor cells and gamma-delta T cells associated genes to be upregulated in meta compared to non-metastatic samples (Fig. S2D). Because myeloid cell polarity based on *SPP1* and *CXCL9* expression is reported to modulate T cell infiltration, and function in HNSCC^34^, we evaluated the relative proportion of tumor associated macrophages (TAM) in cells from metastatic and non-metastatic HNSCC based on the pan-cancer single cell atlas of TAM signature^35^, and found an enrichment of SPP1+ macrophages in metastatic samples (Fig. S2E-F).

These data suggest that in non-metastatic HNSCC tumor cells upregulate epithelial to mesenchymal transition programs contributing to the malignancy, whereas Tumor-T cell interactions specially through MHC-I antigen presentation are important for HNSCC metastasis. Within the CD4+T cell clusters, T cell composition is skewed towards Tregs along with a tumor cell population enriched in matrix associated CAF signature.

### CD4+T cells in metastatic HNSCC promote fibroblast growth by secreting FGF2

Gene programs associated with cellular interactions especially between tumor and T cells distinguished metastatic HNSCC from non-metastatic disease. In the tumor micro-environment both cellular and soluble components play an essential role in mediation of cellular interactions. To gain an insight of the inferred cell interactions, using the single cell RNA based cell interaction analysis tool Liana+^36^, we asked which cell receptor-ligand interactions were associated with tumor cells, monocytes and T cells annotated from in defined niche and non-niche regions.

An overview of the top hundred cell-cell communication inferences between the cells of the defined niche and non-niche regions revealed a pattern where in niche areas of metastatic HNSCC CD4 T cells seem to be the target of most interactions, whereas in non-metastasis, both CD4 T and monocytes shared similar frequency of interactions (Fig. 3A-B). In non-niche regions monocytes seemed to take the center stage of these interactions in metastatic HNSCC whereas the interacting populations remained quite dispersed in non-metastatic setting (Fig S3A-B).

**Fig 3:**
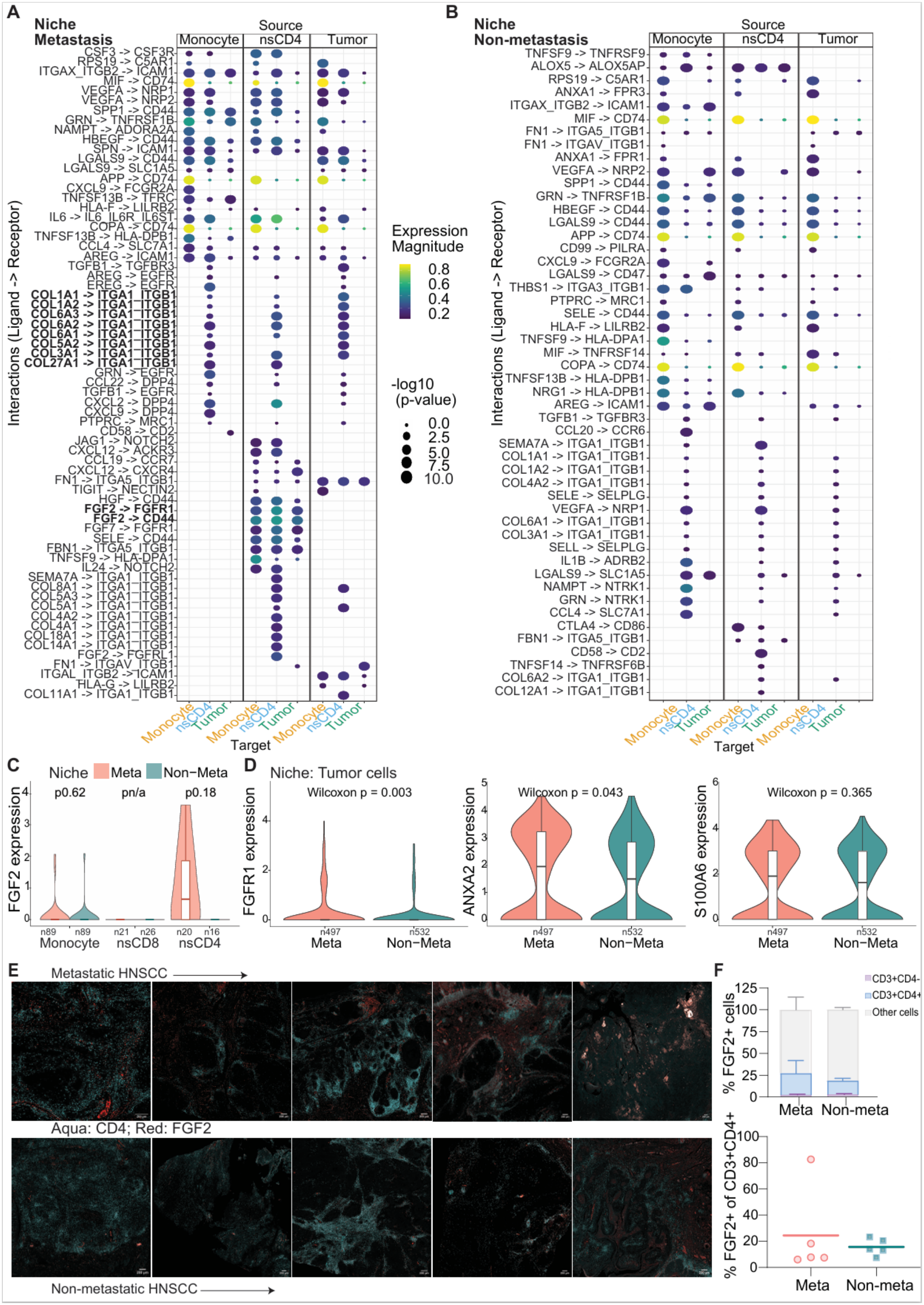
Ligand-receptor interactions of extracellular matrix and fibroblast growth factor in CD4 high density niche areas in metastatic HNSCC. **A.** Top 100 cell-cell interactions (CCI) using Liana+ on annotated cells from niche areas of metastatic samples show naïve stimulated (ns) CD4 receive several collagen associated ligands through integrin receptors and provide fibroblast growth factor 2 (FGF2) to other cells. Color indicates the magnitude of expression and size of the dot represents the probability significance of a given interaction. **B.** CCI pot of top 100 interactions from niche regions of non-metastatic samples show an increased activity of monocytes, and probable receptor interactions between monocytes and T cells such as CTLA4 on T cells interacting with CD86 on monocytes. ECM interactions were relatively rare in non-metastatic niches. **C.** Violin plot showing expression of FGF2 in single cell RNA-seq data on annotated cell populations. Wilcoxon test p value and the number of annotated cells is also shown. **D.** Violin plot showing scRNAseq data for expression of potential receptors of FGF2 on tumor cells from niche areas in metastatic and non-metastatic samples. **E.** Immunofluorescence (IF) images from five pairs of metastatic and non-metastatic HNSCC samples showing distribution of CD4T cells (CD3+CD4+) in aqua and FGF2 in red. **F.** Bar plots showing relative contribution of cell type to total FGF2 signal in metastatic and non-metastatic samples (top), a slightly higher fraction of CD4T expressing FGF2 in two metastatic samples is noted (bottom).

In almost all conditions, CD74 was noted as one of the most highly expressed receptor with inferred ligands *MIF* (macrophage migration inhibitory factor), *APP* (amyloid beta precursor protein), and *COPA* (coatomer subunit alpha). While CD74 is classically expressed on monocytes, at single cell level, its gene expression is also reported in epithelial and endothelial cells of oral cavity under chronic inflammation and malignancy. Notably, the interaction between MIF and CD74 was relatively reduced in metastatic (non-niche) HNSCC compared to non-metastasis. This reduction may result in a myeloid dependent irresponsiveness to CD8 activating perturbation of MIF/CD74 axis through a small molecule CPSI-1306^37^.

Of the notable interactions in CD4 high density niche regions of metastatic HNSCC were between colony-stimulating factor 3 and its receptor CSF3R, while myeloid and stromal cells instead of CD4+T cells are the major producers of CSF3, an enrichment of this interaction pair in the niche area of metastatic HNSCC suggest neutrophil activity, often associated with poor prognosis^16^. Interaction of CXCL9 from monocytes with the DPP4 on CD4+T cells, and of TGFB from tumor cells with the TGFBR1 on CD4+T cells may have implications in limiting the infiltration of effector T cells, and their differentiation towards regulatory subtypes^38,39^.

Additionally, in metastatic niche areas CD4+T cells received several collagen based interactions through integrin receptors. Since a stroma associated mCAF signature was identified in niche tumor cells of metastatic HNSCC, a ligand – receptor pair where fibroblast growth factor 2 (FGF2) from T cells is taken up by tumor cells through its receptors caught our attention (Fig 3C-D, S3C-D). With limited previous reporting of FGF2 secretion from T cells^40^, we asked if CD4+T cells can indeed produce FGF2. To this, we performed immunofluorescence analysis on five meta and five non-meta samples (Fig. 3E), and found that while majority of FGF2 in HNSCC samples is contributed by other cells, about 5-20% of total FGF2 in metastatic HNSCC was contributed by CD4+ T cells (Fig 3F).

Taken together, these data suggest that spatial scRNA seq under functional magnification can provide previously unexplored cell interactions, which when seen in the functional and phenotypic association, can provide novel insights.

### FGF2 induces collagen production in HNSCC and induces matrix associated immune suppression

Having identified that CD4 dense niches in metastatic HNSCC support a fibroblast metaprogram in tumor cells and that CD4+T cells can contribute to this by producing FGF2, we asked how HNSCC cells react to FGF2. To this, we selected two HNSCC cell lines with varying receptor expression, treated them with recombinant human FGF2 (rhFGF2), and analyzed the expression of collagens, highly sourced ligands from tumor cells interacting with T cells in CCI (Fig 4A, S4A). Low dose FGF2 at 10ng/mL didn’t induce mRNA or protein expression of Col1a1 and Col12a1 in short term cultures, but after twelve days of treatment, both FaDu and SCC-25 cells secreted type I and XII collagen in cell supernatant associated with an increase in cellular mRNA expression (Fig 4B-C, S4B-C). These in vitro experiments established that a chronic FGF2 exposure can induce HNSCC cell lines to produce collagens.

**Fig. 4:**
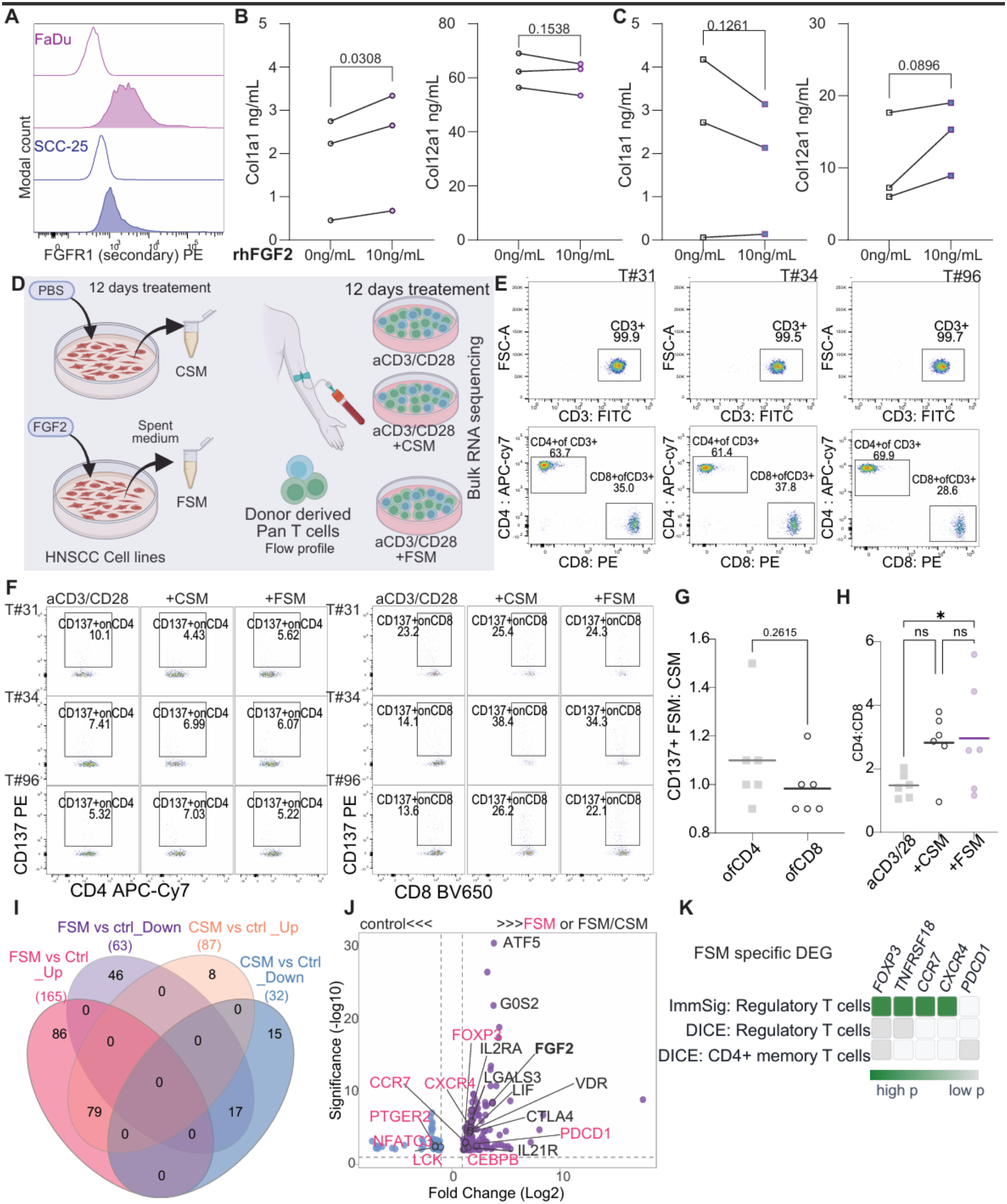
FGF2 stimulates collagen production in HNSCC cell lines that in turn can stimulate T cells to produce more FGF2. **A**. Surface expression of canonical FGF2 receptor FGFR1 on two different HNSCC cell lines—FaDu (purple) and SCC-25 (blue) relative to the secondary antibody staining, showing a higher expression of FGFR1 on FaDu cells. **B.** Paired dot plot showing change in Col1a1 (left) or Col12a1 (right) protein level as detected by ELISA in spent medium from FaDu cells treated with 0 or 10ng/mL FGF2 for 12 days. Statistical results of paired t-test values are shown, each dot represents biologically independent experiment performed with multiple replicates. **C.** Paired dot plot showing spent medium after treatment of SCC-25 cell line with 0 or 10ng/mL FGF2 for 12 days and change in Col1a1 (left) or Col12a1 (right) protein level through ELISA. Paired t-test values are shown for three intendent experiments and ELISA from pooled replicates. **D.** Experimental layout for in-vitro validation experiments where spent media were collected from HNSCC cell lines treated with either 10ng/mL FGF2 (FSM) or equivalent control PBS (CSM) for 12 days. Spent media from three independent experiments was used to treat donor derived T cells from three different donors. Pan T cells were magnetically enriched from donor peripheral mononuclear cells (PBMC) and incubated with antiCD3/CD28 alone or in combination with CSM (control spent) or FSM (FGF2 treated spent) for 12 days in duplicates. Flow cytometric evaluation of CD3/CD4/CD8 was performed on day of isolation and along with additional profiling for CD69 and CD137 on day 12 at which point the cells were collected for bulk-RNA sequencing. **E.** Flow cytometric evaluation of CD3 magnetic enrichment and CD4, CD8 frequency distribution on donor derived T cells on day 0. **F.** Representative pseudo color plots for CD137 expression on CD4T (left), and CD8T (right) on T cells from three donors (rows) in three conditions (columns). **G.** Change in CD137 surface expression after T cell treatment with FSM compared to CSM is shown in the dot plot which suggests a lower CD137 expression on CD8T cells compared to CD4T cells. **H.** Dot plot showing the ratio of CD4 to CD8 positive CD3 cells in pan-T samples treated wither with antiCD3/CD28 microbeads alone or in combination with CSM or FSM. Results from one-way ANOVA, Fisher’s LSD are shown (*p<0.05). **I.** Differential gene expression analysis was performed between T cells treated HNSCC cell line spent media versus control media in the presence of anti CD3/CD28. While cell line spent media was largely responsible for several gene expression level changes, media from HNSCC cells treated with FGF2, showed a higher number of differential genes. **J.** Volcano plot showing significantly different genes, common in CSM and FSM are shown in black and in pink are FSM specific (differential only with FSM). CTLA4, FGF2, IL2RA, LIF are upregulated in T cells treated with HNSCC cell line spent media, upregulation of FOXP3, PDCD1, and downregulation of NFTAC3 and LCK was FSM specific. **K.** Gene ontology enrichment of FSM specific (86) upregulated genes in T cells against Immune Sig DB and DICE show enrichment of T reg terms.

We then asked if the secretome of FGF2 induced HNSCC cells have an effect on T cells. To this, we collected three batches of spent media from FGF2 or equivalent control treated HNSCC cell lines where an increased collagen in FGF2 spent (FSM) was confirmed. T cells from three healthy donors were then incubated with control spent (CSM), FSM and fresh medium in presence of activating antiCD3/CD28 microbeads and 50units of IL2 (Fig 4D-E). At the end of 12 days incubation period, T cells were collected for bulk RNA sequencing and flow cytometer profiling for activation markers CD69 and CD137 in combination with CD3, CD4 and CD8. While the CD69 expression saturated on both CD4 and CD8 T cells, CD137 expression on FSM treated CD8+ T cells was lower than CSM in 2 of 3 donors (Fig. 4F-G, S4D-E). Of note, the ratio of CD4 to CD8 increased after HNSCC spent media treatment, suggesting a selective disadvantage to CD8+T cells (Fig 4H).

Differential gene expression analysis suggested some common effects of HNSCC spent media as 79 genes were commonly upregulated, and 17 were common downregulated in FSM and CSM compared to control. However, more than half of the differential genes in FSM versus control were specific to FSM treated condition (Fig. 4I). On a closer look, checkpoint receptor *CTLA4*, cytokine receptor *IL2RA* or CD25, inhibitory galectin *LGALS3*, and the fibroblast growth factor *FGF2* were upregulated in CSM and FSM treated T cells compared to control. *CD8A* was found to be downregulated in CSM treated T cell. In FSM specific effects were the downregulation of the T cell receptor (TCR) activation associated kinase *LCK*, and nuclear transcription factor *NFATC3* in addition to the upregulation of master switch of regulatory T cells *FOXP3*, and programmed cell death ligand *PDCD1* (Fig. 4J). Ontology analysis on FSM specific upregulated genes against immune signature database enriched for regulatory T cells signature (Fig. 4K).

Multiplex immunofluorescence analysis using pan-cytokeratin, CD4 and col1a1 showed an eccentric pattern where in most metastatic HNSCC samples bombs of tumor and CD4 cells were packaged in type I collagen pouches, whereas in most non-meta samples CD4 T signal remained dispersed with tumor and col1a1. A significantly fewer CD4+T cells were found next to the tumor cells within one cell distance of twenty five pixels, confirming a relatively lower T cell infiltration of tumor in metastatic HNSCC compared to non-meta samples (Fig. S4F).

Together, these data suggest that a chronic exposure to FGF2 can induce matrix-CAF signature in HNSCC cells which in turn can further induce FGF2 expression in T cells along with the Treg gene signature.

## Discussion

Head and neck squamous cell carcinoma (HNSCC) is the main type of head and neck cancer accounting for about 90% of total cases where response to tumor resection surgery and radiotherapy provides a 5-year overall survival rate of about 70%-90%. However, in refractory, recurrent and metastatic settings only one in five patients survives with a median duration of only about a year ^4^. Immune checkpoint inhibitors (ICI) are given as the first line treatment in locoregionally advanced, recurrent and metastatic conditions, but show limited survival benefit in unselected population ^41^. Immune cell organization is reported to affect the disease outcome and response to immunotherapy ^15,17^ but rarely studied in the context of metastasis.

Here, by spatially defining CD4+ immune cell organization into dense niches, and sparse non-niches, we asked how malignant programs and tumor-immune interactions differ between metastatic and non-metastatic HPV negative HNSCC. Malignant programs start to diverge from normal programs in the spatial context of CD4 dense niches, which otherwise remained unnoticeable. Metastatic HNSCC tumor cells enriched for extracellular matrix associated and inflammatory CAFs in CD4 dense clusters. An association between iCAFs and unfavorable prognosis in HNSCC has been previously noted^42^ along with improved drug delivery and attenuated tumor growth with extracellular matrix targeting intervention^43^.

Tumor cell intrinsic gene signature revealed that modulation of T cell mediated interactions, specially through MHC-I antigen presentation is the key defining differential feature of metastatic tumors compared to non-metastatic HNSCC. CAFs with high MHC-I and galectin9 expression are reported to form a trap where CD8 anti-tumor activity is dampened^14^. Observation of the distinct fibroblast coupled partial EMT programs at the invasive front where tumor and T cells interact from the myeloid associated EMT in the tumor core, suggest an importance of T cell niches and further strengthen the importance of immune cells spatial organization ^11^. While the association between extracellular matrix and regulatory T cells has been speculated in HNSCC^44^, inferred cell interaction analysis hinted a previously undefined role of CD4+T cells: actively supporting the matrix associated CAF phenotype by providing fibroblast growth factor 2.

In vitro experiments validated a role of FGF2 in promoting matrix associated phenotype in HNSCC cell line models. Notably, the HNSCC cell line secretome was able to induce FGF2 transcription in healthy donor derived T cells. Spent medium collected from HNSCC tumor cells treated with FGF2 further induced a regulatory T cell signature. While concerns regarding the alteration of its canonical receptor in metastatic solid cancers has been raised^45^, only anecdotal reports of FGF2 blockade in metastatic settings are available^46^.

In conclusion, our data suggest that immunomodulation through tumor-T cell interaction determine the metastatic potential of HNSCC where instead of physically evading T cell interactions, tumor cells attract and trap the T cells, the resulting tumor-immune cell clusters are speculated to provide an immune protection to metastasizing tumor cells^47^. While the effect of this immunomodulation largely seems to come from fibroblast associated features of cancer cells, T cells may also contribute to it by providing essential cytokines. This could also in part, explain why only one kind of immune checkpoint blockade such as anti PD1 using pembrolizumab or nivolumab show limited benefit^41^ in HNSCC. With increasing evidence of matrix associated immunosuppression in HNSCC, stroma targeted interventions with regards to tumor and immune cells need careful consideration. ^11,48^

## Acknowledgements

We thank the patients and their families for their consent and participation in the cancer research. M.P.C. acknowledges support from the European Research Council (Consolidator Grant 101170335), the Oncode Institute, NWO (the Netherlands Organization for Scientific Research) Vidi and Aspasia Grants, Stichting Ammodo Grant, and Erasmus MC-TU Delft-EUR Flagship Grant. We thank the Josephine Nefkens Cancer Program for infrastructural support. T.Y.C. acknowledges PhD fellowship support provided by the Ministry of Education in Taiwan.

## Ethics declarations

### Competing interests

The other authors declare no competing interests.

---

**Suppl Fig. 1:**
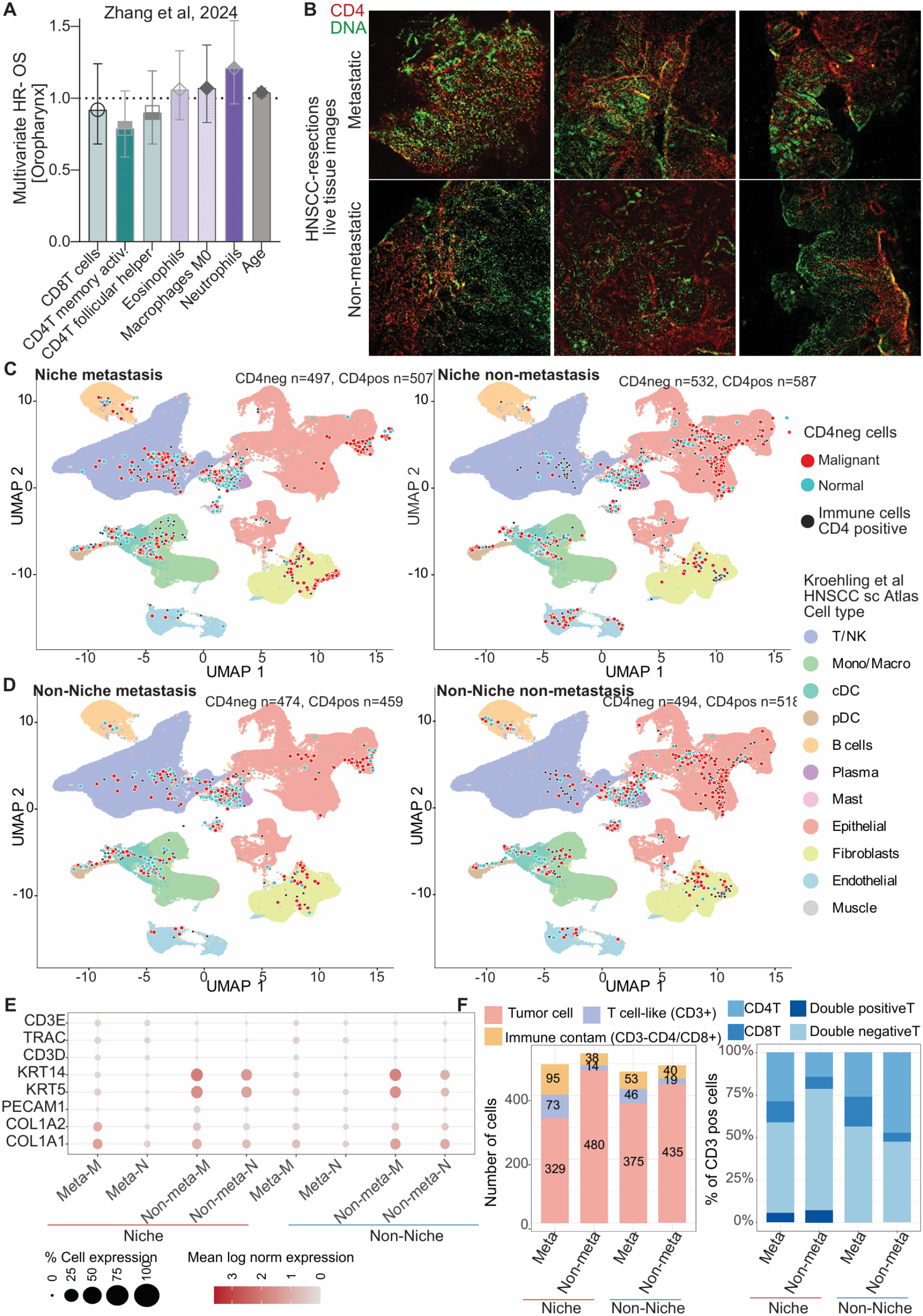
Importance of immune defined niches in functional spatial transcriptomics. **A.** Multivariate analysis of hazard ratio on overall survival of HNSCC, specifically in oropharyngeal tumors shows association of CD4T cells with good prognosis-data from Zhang et al. However, metastasis remains single most important, independent poor prognostic marker, therefore studying CD4 population and their function within immune clusters is of high importance. **B**. Image photographs of metastatic and non-metastatic samples (n=3, each) stained for CD4 and DNA before identification of CD4 high density ‘niche’ and low density ‘non-niche’ associated photolabeling and cell isolation using our custom ultrawide field of view (UFO)-photoactivation platform. **C**. UMAP projection overlay of cells from niche areas in metatstatic and non-metastatic HNSCC samples. Clusters were defined by the recent HNSCC spatial atlas published by Kroehig et al. Cell annotation from scMalignant Finder shows a specific enrichment of fibroblast (yellow cluster on map) in metastatic niche compared to epithelial (peach cluster on map) in non-metastatic niche region. **D**. UMAP projection of non-niche cells on published single cell atlas. **E**. Dot plot showing relative expression of lineage defining markers in CD4 negative cells from HNSCC single cell atlas, hinting towards a relative contamination of CD3 expression in cells annotated ‘malignant’ by scMalignant Finder, and their relative enrichment in metastatic HNSCC.**F.** Bar graph showing number of CD4 negative cells expressing T cell markers where about one third of total CD4 negative cells in metastatic niche were CD3 or CD8 (left), of the CD3+, more than 50% were double negative for CD4 and CD8, reasoning a mis annotation of potentially normal double negative T cells as ‘malignant ‘ through scMalignant Finder due to the transient state of DNT. In further analyses, CD3+T cells were removed from collected CD4negative cells for an enriched analysis of tumor cells in different conditions.

**Suppl Fig.2:**
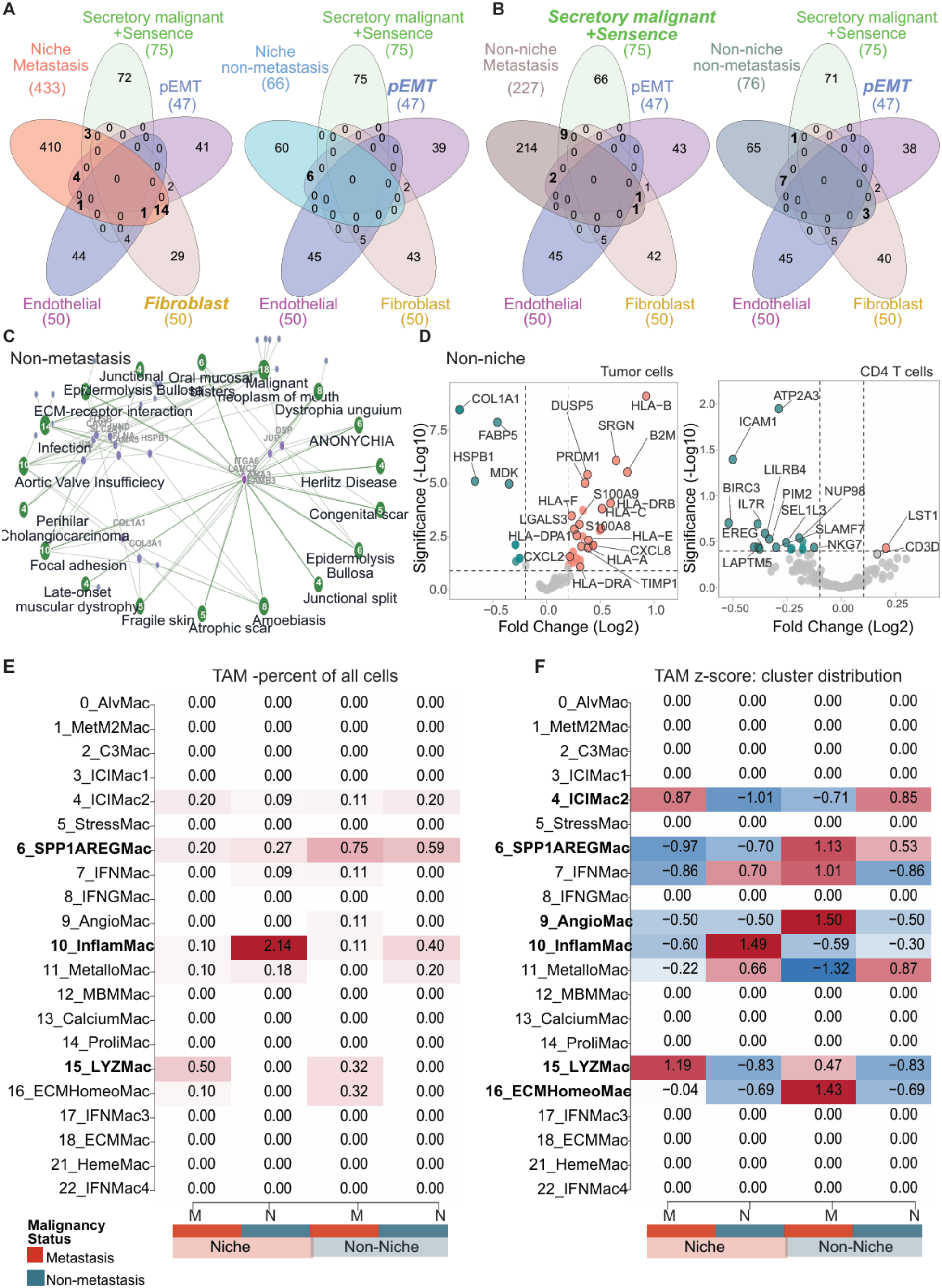
Metastatic spatial gene programs differ in the context of immune clusters. **A.** Overlay of genes specifically associated with metastatic (left) or non-metastatic (right) tumor cells with genes associated with select spatial programs described by Simkin et al in Nature Genetics, 2026; suggesting an enrichment of Fibroblast associated programs in metastatic tumor cells collected from high CD4 density niche areas, whereas non-metastatic tumor cells showed some degree of overlap with partial EMT regardless of their collection site defined by CD4 densities. **B.** Spatial program overlay suggests non-niche metastatic HNSCC tumor cells to be associated with secretory malignant and senescent programs. **C.** Gene network analysis of non-metastatic tumor cells shows enrichment of disease terms such malignant neoplasm of mouth, infection, focal adhesion. **D.** Volcano plot showing expression of immunomodulatory markers in non-niche tumor (left) or CD4+ cells. **E**. Heatmap distribution of tissue associated macrophage clusters defined by Coulton et al, 2024, showing an overall higher frequency of inflammatory macrophages in cluster 10 in niche non-metastatic cells. **F.** Cluster distribution z-score across four conditions shows a relative enrichment of cluster 6: SPP1 and AREG expressing macrophages in cells from non-niche areas of metastatic samples.

**Suppl Fig3:**
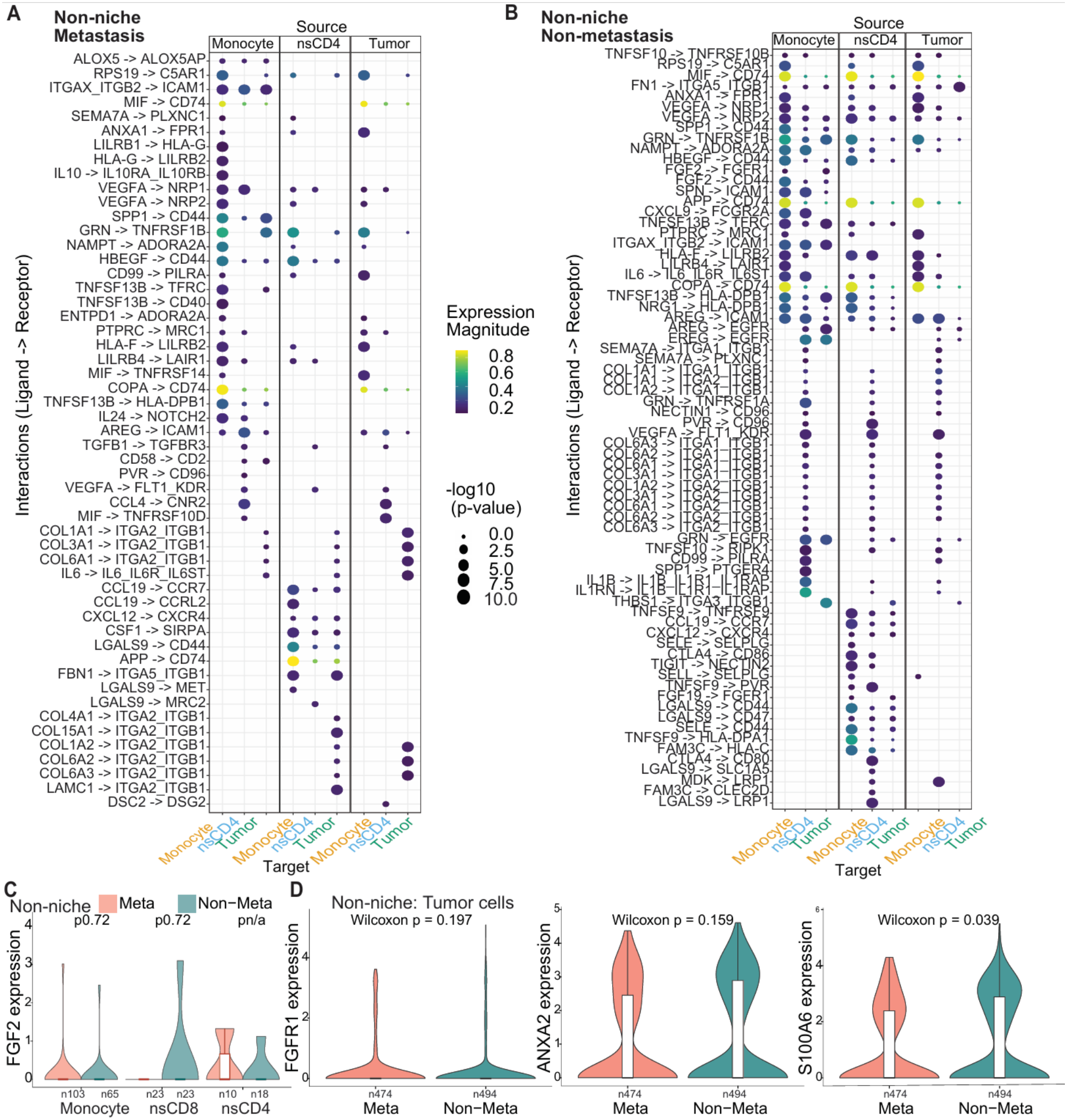
**Increased monocyte activity in non-niche regions**. **A**. CCI analysis of top 100 interactions through Liana showing a higher amount of ligand sourced from monocytes, largely in autocrine pattern. **B.** Non-niche cells in non-metastatic samples showing a relatively higher probability of interleukins signaling within top 100 interactions. **C.** Volcano plot showing expression of FGF2 from scRNA seq data in non-niche cells. **D.** Plots showing expression of FGF receptor expression on tumor cells from non-niche areas.

**Suppl Fig.4:**
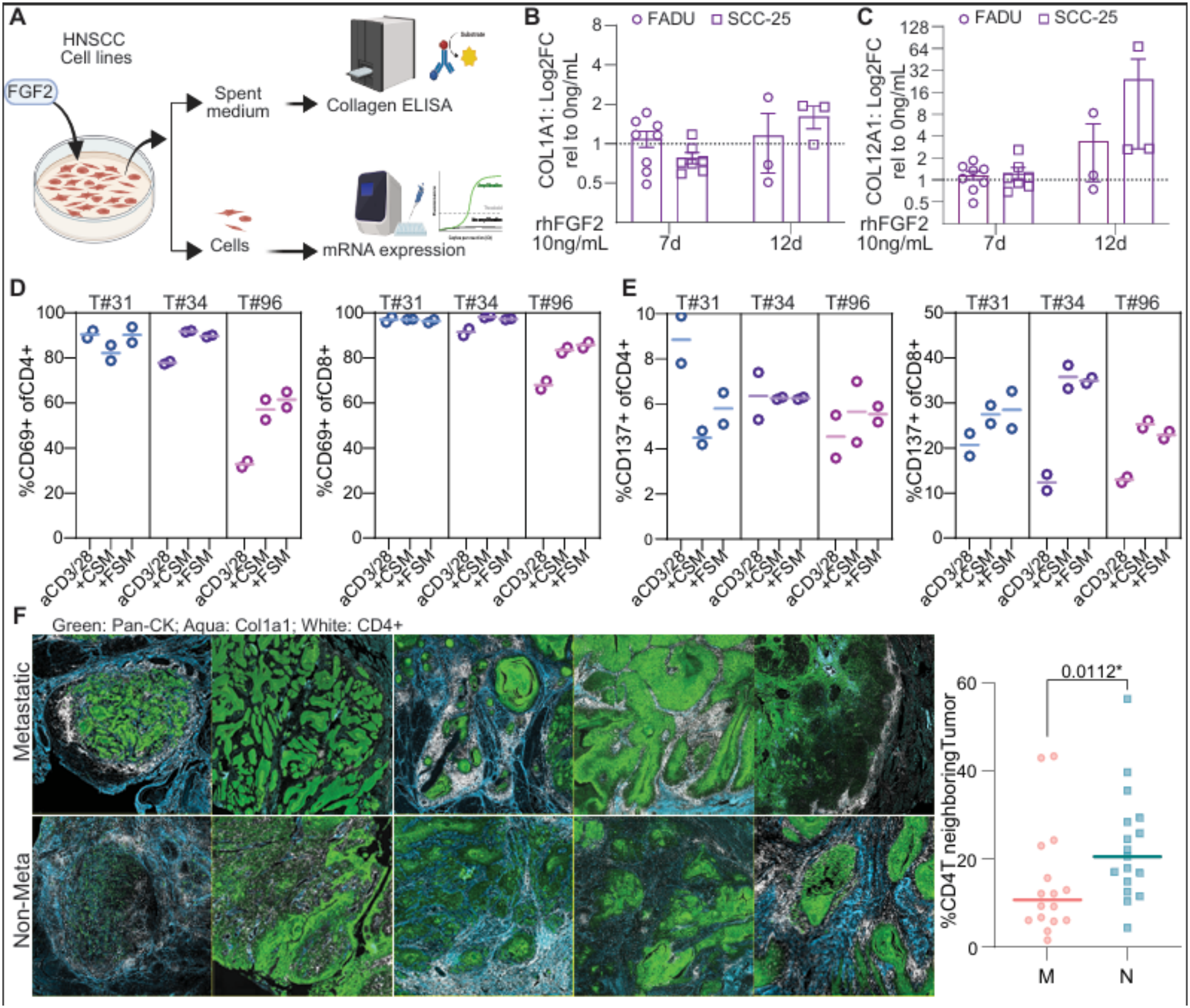
Lower CD4 infiltration of metastatic HNSCC. **A.** Schematics of in vitro validation experiments where HNSCC cell lines were either treated with FGF2 or equivalent volume of PBS and spent media were collected for ELISA based protein estimation and cell pellets were collected for RNA extraction and RT-PCR. **B.** Relative mRNA expression of COL1A1 (left) and **C.** COL12A1 (right) gene in FaDu and SCC-25 at day 7 and day 12, short term incubations for 30min, 4h, 24h, and 72h were also done but didn’t show a noticeable increase. Each point is an independent experiment, where three or more technical replicates were averaged. **D.** Nested dot plot showing percent of cells positive for CD69 of CD4T (left), and CD8T (right), each dot is one replicate, incubated with a given treatment for 12 days. **E.** Dot plot showing percent of cells expressing CD137 on CD4 (CD4T (left), and CD8T (right). **F.** Immunofluorescence (IF) images from five pairs of metastatic and non-metastatic HNSCC samples showing expression pattern of collagen type 1 relative to CD4T and tumor cells, metastatic samples show a deposition of col1a1 (aqua) outside tumor (green-pan cytokeratin) and CD4T cell (white) cells. A total of 11 metastatic samples and 17 non-meta samples were subjected to IF staining. Dot plot showing relative infiltration of CD4T cells into tumor core by calculating number of CD4T cells adjacent to pan-cytokeratin positive cells within 25 pixel radius (one cell diameter) in percentage, suggesting a higher CD4T infiltration in non-metastatic HNSCC (N) compared to metastatic HNSCC (M).

## Notes

### Competing Interest Statement

The authors have declared no competing interest.

